# Is spatial attention rhythmic? No evidence for behavioral oscillations in sensitivity, criterion, or response time

**DOI:** 10.64898/2026.12.13.773770

**Authors:** Jason Samaha

## Abstract

The question of how spatial attention is distributed over time has long been of interest in cognitive psychology and neuroscience. In contrast to the traditional notion that spatial attention is sustained over time at a relevant location, recent studies have observed theta (3-8 Hz) rhythmic fluctuations in attentional performance, suggesting that spatial attention rhythmically samples prioritized and de-prioritized locations. However, rhythmic theories of attention have been met with some controversy due to unsuccessful replications, an inconsistent array of conditions, behavioral measures, and frequency ranges over which attentional rhythms do or do not manifest, and ongoing debate about the appropriate statistical approach to quantifying behavioral rhythmicity. Here we tested for behavioral rhythms in a standard spatial cueing paradigm in two separate experiments (n=30 each) using signal detection measures to tease apart potential effects of sensitivity or criterion with a large trial count (1,600-1,800 trials per participant). We observed replicable effects of attention on task performance (sensitivity and response time) in both experiments, but found no significant rhythmicity in any behavioral measure or frequency range in either experiment. Our results suggest that the question of how attentional resources are distributed across time may still be unresolved.

## Introduction

Spatial attention is a key mechanism for allocating limited processing resources towards information at behaviorally relevant locations while suppressing processing at irrelevant locations. Decades of research has analogized visual spatial attention to a spotlight, which can be voluntarily and covertly directed towards regions of space (Posner et al., 1980), narrowed or broadened across the visual field (Eriksen & Yeh, 1985), and which may (or may not) scan across an analog representation of space as it moves from one location to another (Cave & Bichot, 1999). The question of how spatial attentional resources are distributed across time, however, has been the subject of much recent research and debate.

Classical models have largely assumed that, once oriented towards a specific location, attention is sustained at that location in anticipation of an upcoming stimulus (Melcón et al., 2025; Posner et al., 1980). However, a recent wave of research on the temporal dynamics of attention have challenged this view and suggest, instead, that attention rhythmically fluctuates between attended and unattended locations in the theta frequency range between 3-8 Hz (for reviews, see Fiebelkorn & Kastner, 2018; Gaillard & Ben Hamed, 2022; Kienitz et al., 2022). Evidence for this rhythmic theory of attention initially came from two seminal behavioral studies which used a dense sampling approach to measure attention-related performance at multiple cue-target intervals, affording the construction of a trial-averaged time course of behavioral changes following a spatial cue. Landau & Fries (2012) and Fiebelkorn et al. (2013) both used detection tasks and analyzed the hit rate time series using a fast Fourier transform (FFT) to capture behavioral rhythmicity. Both studies observed hit rate fluctuations in the theta range which, importantly, were counter-phased between attended and unattended locations, suggesting attention rhythmically switches between prioritized and deprioritized locations.

While several subsequent studies have (partially) replicated the basic observation of theta-rhythmic fluctuations in post-cue behavioral time series (Dugué et al., 2015; Fiebelkorn et al., 2018; Galas et al., 2025; Gallina et al., 2024; Helfrich et al., 2018; Michel et al., 2022; Senoussi et al., 2019; Song et al., 2014), there have been notable failures to directly or conceptually replicate (Michel & Busch, 2023; van der Werf et al., 2022, 2023), seemingly inconsistent variation across studies in the exact frequency, conditions, and behavioral measures that show rhythmicity (Galas et al., 2025; Huang et al., 2024; Michel et al., 2022; Senoussi et al., 2019; Song et al., 2014, 2014; Yang et al., 2025), as well ongoing debate about the correct analytical approach for capturing genuine rhythmicity in behavioral time series while appropriately controlling false positive rates (Brookshire, 2022; Tosato et al., 2022). Therefore, there is currently still a question regarding how robust and widespread attentional rhythms are and which behavioral metrics best capture any putative rhythmic effects.

The present experiments were initially motivated by two questions. First, given that prior findings of rhythmic visual attention have mostly been found by analyzing the time course of hit rate or response time (RT) changes (Fiebelkorn et al., 2013, 2018; Helfrich et al., 2018; Landau et al., 2015; Landau & Fries, 2012; Song et al., 2014), we assumed we would replicate these findings and wanted to further test whether any hit rate fluctuations were driven by an underlying change in sensitivity or criterion. To this end, Experiment 1 used a dense sampling exogenously cued signal-in-noise detection task that enabled the presentation of target absent trials (i.e., noise) at the same moments in time after the cue as on target present trials (signal + noise). Second, we hypothesized that if spatial attention scanned across an analog representation of space with a constant velocity, then the peak frequency of the behavioral time course should decrease with increasing eccentricity (i.e., as the spotlight needs to cover a longer distance). This latter prediction is motivated by earlier proposals that spatial attention must pass over intermediate locations in an analog internal spatial representation as it moves from one location to the next (for review, see Cave & Bichot, 1999). Therefore, Experiment 1 also varied the eccentricity of the cued locations in order to test whether the peak frequency of theta rhythmicity in the behavioral time series decreased with increasing eccentricity. However, the data from Experiment 1 did not show the expected theta fluctuations in the hit rate time series or in the time series of sensitivity, criterion, or RTs. Therefore, Experiment 2 was run with no eccentricity manipulation and with more trials focused on the early cue-target interval in order to potentially capture any behavioral rhythm before it decayed. Experiment 2, however, also did not find evidence of attentional rhythmicity in any behavioral measure. These new results suggest that rhythms in spatial attention may not be as widespread a phenomenon in human behavior as previously thought.

## Results

### Experiment 1

In Experiment 1, an endogenous spatial cue (see Figure 1) indicated the likely location (80% validity) of an upcoming stimulus comprised of a near-threshold luminance grating embedded in uniform white noise (50% of trials) or noise only (50% of trials). Participants (n=30), were tasked with reporting the presence or absence of the target grating as quickly and accurately as possible. The inclusion of noise only (i.e., target-absent trials) was critical as it allowed us to construct both hit rate and false alarm rate time series at the same post-cue time points affording computation of the signal detection quantities sensitivity (d’) and criterion (c). We sampled cue-target interval (CTI) values uniformly every 33 ms (i.e., at ~30 Hz) between 300 and 1300 ms post-cue offset and the horizontal eccentricity of the left and right locations varied across blocks between 4, 8, or 12 degrees of visual angle (DVA). Because previous attempts at replicating attentional rhythmicity may have failed due to low trial counts in the behavioral time series (Fiebelkorn, 2022; van der Werf et al., 2022), each of the 30 participants completed two sessions of testing (on separate days) resulting in ~1,800 trials per subject, resulting in approximately double the amount of data in (Fiebelkorn et al., 2013; Landau & Fries, 2012).

**Figure 1.**
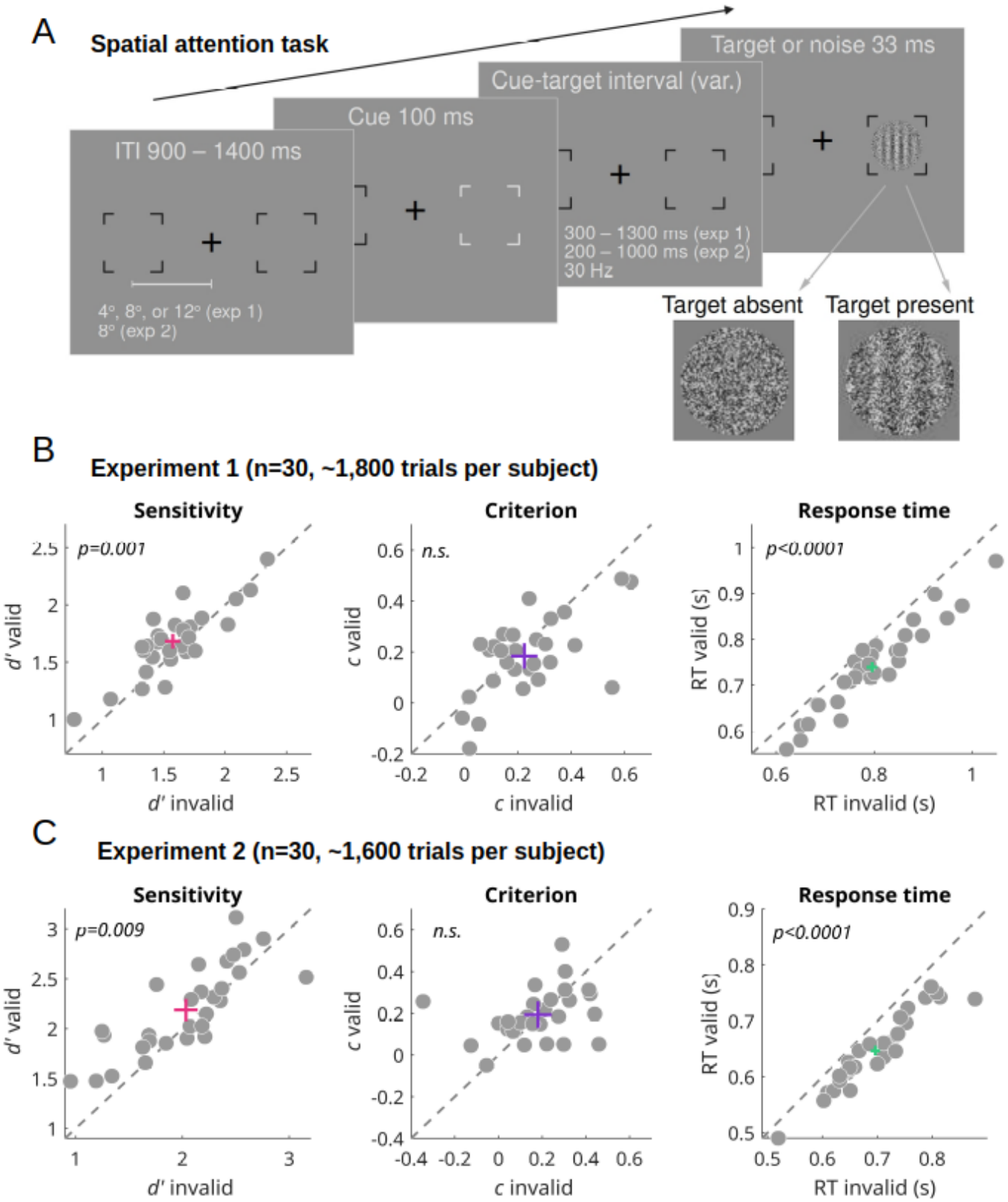
Task design and attentional effects on behavior for Experiments 1 and 2. A) Participants detected the presence or absence of grating targets embedded in white noise which were spatially cued via a change in placeholder luminance. Cues were 80% valid (as shown in this example trial) and were followed by a variable cue-target interval (CTI) between 300 and 1300 ms in Experiment 1 or between 200 and 100 ms in Experiment 2. Eccentricity varied across blocks in Experiment 1 between 4, 8, and 12 DVA and was fixed at 8 DVA in Experiment 2. B) Valid spatial cues enhanced detection sensitivity and speeded RTs without changing criterion in Experiment 1. C) Valid cues also enhanced detection sensitivity and speeded RTs without changing criterion in Experiment 2.

We first assessed whether the attentional cues enhanced detection performance. Figure 1B shows the main effects of attention on sensitivity (d’), criterion (c), and RT for each subject collapsing across eccentricity. Repeated-measures ANOVAs using validity (valid, invalid) and eccentricity (4, 8, 12 DVA) to predict behavior indicated that valid cueing significantly enhanced d’ (*F*(1,58) = 13.07, *p* = 0.001) and significantly hastened RTs (*F*(1,58) = 105.00, *p* < 0.001), without changing criterion (*F*(1,58) = 1.87, *p* = 0.182). Larger eccentricities led to slower RTs (*F*(2,58) = 4.14, *p* = 0.021) but no change in criterion (*F*(2,58) = 1.56, *p* = 0.218) or sensitivity (*F*(2,58) = 1.37, *p* = 0.262). The lack of eccentricity effect on d’ was expected since stimulus contrast was thresholded separately for each eccentricity (see Methods). Lastly, eccentricity did not interact with validity to predict any behavior (all *ps* > 0.083), suggesting that attentional effects were largely consistent at each eccentricity. Collectively, these results replicate well-known effects of spatial attention, suggesting that attention boosts perceptual sensitivity and speeds up responses across the visual field without altering detection criterion.

We next analyzed the time course of hit rate, sensitivity, criterion, and RT across the 300 to 1300 ms following cue offset using an FFT (see Methods). Because the putative attention rhythm samples attended and unattended locations in alternation, the resulting behavioral time courses should be counter-phased between valid an invalid trials, as was found in some previous studies (Fiebelkorn et al., 2013; Landau & Fries, 2012). Therefore, subtracting valid from invalid trials should make the behavioral oscillation even more pronounced in addition to isolating attention-related effects from any other more general perceptual or motoric sampling rhythm that might influence behavior over time independent of spatial attention.

Group-averaged time courses on valid minus invalid trials for each behavioral measure are shown in Figure 2 (left column). There was no apparent rhythmicity in the group data, however, grand averages may obscure rhythmic behavior in individual subjects that happens to not be aligned in phase across participants. Therefore, we quantified oscillatory amplitude in each subject by computing an FFT of individual time series prior to averaging. For significance testing, we compared the group-averaged amplitude spectra between 1 and 15 Hz (the Nyquist frequency) to the 95^th^ percentile of a distribution of group-averaged spectra derived by shuffling-in-time each subject’s behavioral time series repeatedly prior to FFT (see Methods). Although the shuffling-in-time approach for null hypothesis testing has been recently criticized for being too liberal as it tests the hypothesis that there is no temporal structure at all in the data rather than specifically testing for rhythmic temporal structure (Brookshire, 2022), we nevertheless started with this approach, in keeping with previous studies (Fiebelkorn et al., 2013; Landau & Fries, 2012). We reasoned that a liberal method should maximize sensitivity to find any effect which could subsequently be scrutinized with more stringent analysis to assess robustness. We present results both before correction for multiple comparisons across frequencies and using the Max-Based correction procedure (Nichols & Holmes, 2002), which was previously found to jointly maximize sensitivity and specificity compared to other correction procedures in simulated time series (Tosato et al., 2022).

**Figure 2.**
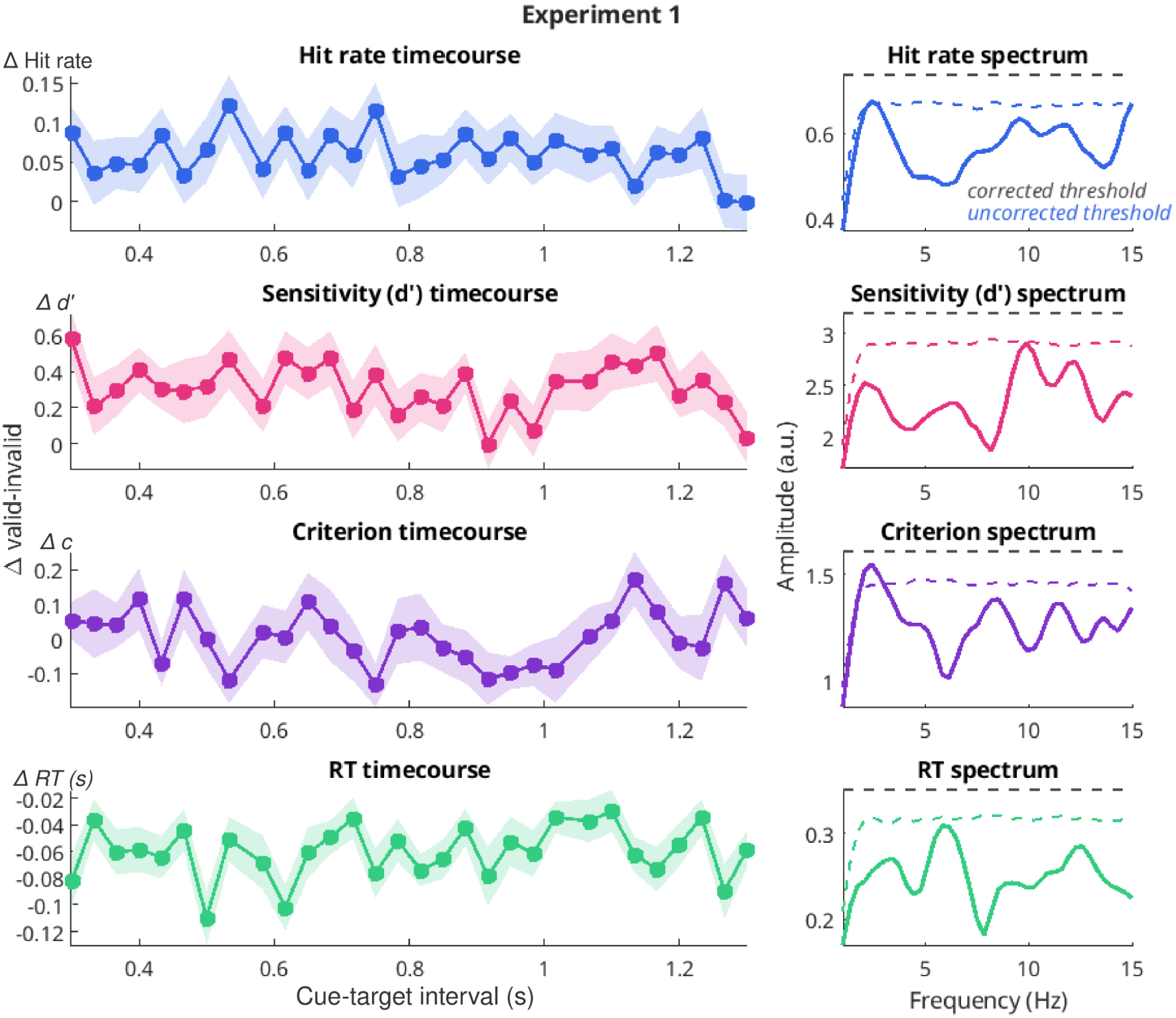
No evidence for theta-rhythmic attentional sampling in Experiment 1. The time course of the attentional effect (valid-invalid; left column) showed no apparent rhythmicity in hit rates, d’, criterion, or RT. Rather, hit rates, d’, and RT, were consistently enhanced by valid cues across the entire CTI. Shaded bands denote ±1 SEM. FFT-derived amplitude spectra (right column) confirmed a lack of statistically significant peaks in amplitude, particularly around the theta (3-8 Hz) range. Dashed colored lines on each spectra denote the 95% percentile of permuted (shuffled-in-time) amplitude distributions, forming an uncorrected significance threshold. Black dashed lines denote the Max-Based threshold corrected for multiple comparisons across frequencies.

As can be seen in the right column of Figure 2, none of the four behavioral measures exhibited significant (corrected) rhythmic attentional fluctuations at any frequency. Only criterion showed an uncorrected significant peak at 2.3 Hz, below the traditional theta range. Notably, the effects of attention on hit rate, d’, and RT appear relatively constant across the CTI. Repeating the analysis separately for each eccentricity also did not reveal any significant effects after correction for multiple comparisons in any behavioral metric (Supplementary Figure S1). Analyzing invalid and valid trials separately did not reveal any significant effects after multiple comparisons correction in any behavioral measure on invalid trials and only a significant corrected effect for criterion at 3.4 and 3.7 Hz, but not for hit rate, d’, or RT on valid trials (Supplementary Figure S2). Collectively, these results indicate that attention-related effects (i.e., valid-invalid) on hit rates, d’, criterion, and RT are relatively stable over time although there may be some low-frequency rhythmicity in criterion over time but only on validly cued trials.

#### Experiment 2

Failing to find the expected attentional rhythms in Experiment 1, we designed a follow up experiment that removed the eccentricity factor (eccentricity fixed at 8 DVA) and concentrated our CTI measurement points closer to the cue onset to better capture any cue-induced attentional rhythm before it decayed. The only other differences in Experiment 2 was the use of a pre-task staircase procedure to estimate contrast detection thresholds rather than an online staircase (as was used in Experiment 1). We reasoned this would eliminate trial-to-trial variability in stimulus contrast which may add unintended variability to time series estimation. This also led us to reduce the main task trial count from 1,800 per subject (Experiment 1) to 1,600 (Experiment 2) to account for the additional pre-task staircasing trials.

Figure 1C shows the effects of attention on d’, criterion, and RT across the 30 participants in Experiment 2. Replicating what was found in Experiment 1, we observed that valid cueing led to higher detection sensitivity (*t*(29) = 2.76, *p* = 0.009), faster RTs (*t*(29) = 11.14, *p* < 0.001), and no change in criterion (*t*(29) = 0.37, *p* = 0.711). Examining the time course of attentional modulations and associated amplitude spectra (Figure 3) also revealed no significant spectral amplitude in any behavioral measure after correction for multiple comparisons. RTs showed an uncorrected significant peak from 10.4 – 11.6 Hz and criterion showed an uncorrected significant peak at 2.9 Hz. Analyzing valid and invalid trials separately also showed no corrected significant effects for any behavioral measure or any frequency (Supplementary Figure S3). We also checked whether null results were driven by averaging behavioral time series across experimental sessions (which were separated by several days). If any putative attentional oscillation is not phase-consistent over a span of days, the previous analyses may be washing out potential effects.

**Figure 3.**
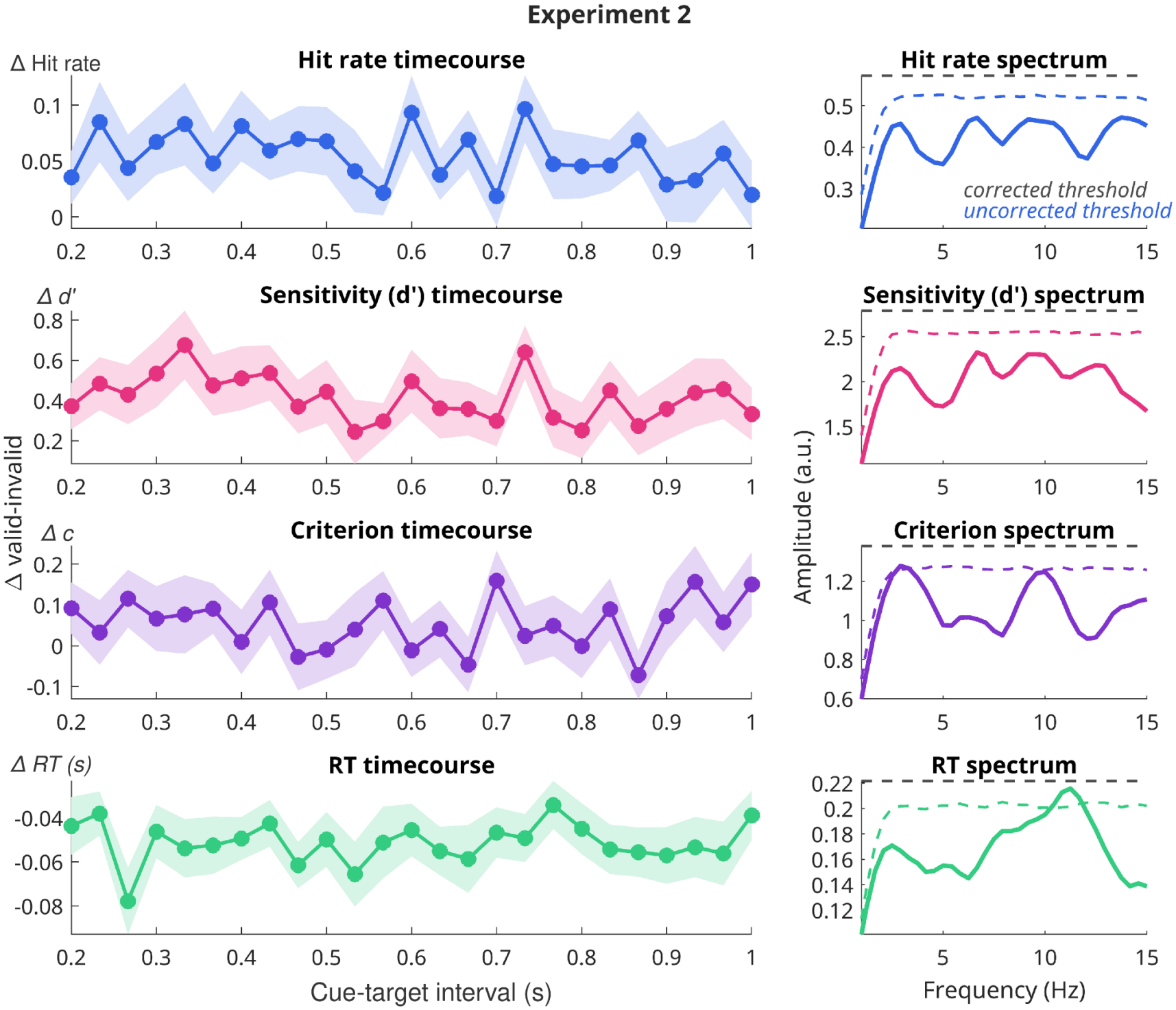
No evidence for theta-rhythmic attentional sampling in Experiment 2. Same conventions as Figure 2.

However, computing amplitude spectra within each session first before averaging across sessions revealed no significant (corrected) results in either Experiment 1 or Experiment 2 (Supplementary Figure S4), suggesting cross-day phase variability is not driving the null findings. Lastly, analyzing left and right visual field target trials separately also did not reveal any significant (corrected) results in either Experiment 1 or Experiment 2 (Supplementary Figure S5).

#### Evidence supporting the null hypothesis

Our analysis of behavioral amplitude spectra so far suggests that detection behavior and speed does not demonstrate significant theta rhythmicity between valid and invalid locations in either experiment. To quantify evidence for or against the null hypothesis of non-rhythmicity, we used a binomial likelihood ratio approach as advocated for in (Schwarzkopf & Huang, 2024). Briefly (but see methods), we computed the ratio of the probability that the observed number of subjects with significant effects at a given frequency and behavioral measure arose from random chance assuming a false positive rate of 0.05 (i.e., alpha) versus from a real effect that could only be detected in 25% of subjects due to a lack of measurement sensitivity (i.e., a sensitivity of 1 minus a type-II error rate of 0.75). We chose a sensitivity of 0.25 as a conservative estimate that would not strongly push the results in either direction (towards H_0_ or H_1_), however the actual sensitivity of our procedure is arguably higher given that we used a large number of trials per subject, individually-titrated stimulus contrasts ensuring performance was in a sensitive rage, and a shuffling-in-time permutation method which has been shown to have high sensitivity (though likely at the cost of a high false positive rate (Brookshire, 2022)).

As shown in Figure 4A (top panel), the evidence from Experiment 1 favored the null hypothesis by a factor of 10 or more for most behavioral measures and most frequencies, with the exception of inconclusive evidence (<10 and >1/10) for ~1-2 Hz rhythmicity in hit rates, d’, and criterion, 4.4 Hz rhythmicity in criterion, and ~9-11 Hz rhythmicity in hit rate and d’. No frequency or measure provided compelling evidence in favor of the alternative hypothesis. In Experiment 2 (Figure 4B; top panel), evidence largely favored the null by a factor of 10 or more except for inconclusive evidence for 1-2 Hz criterion and hit rate fluctuations, ~6-8 Hz hit rate and d’ fluctuations, and ~10-12 Hz RT and d’ fluctuations. No frequency, however, showed compelling evidence (>10) in favor of the alternative hypothesis.

**Figure 4.**
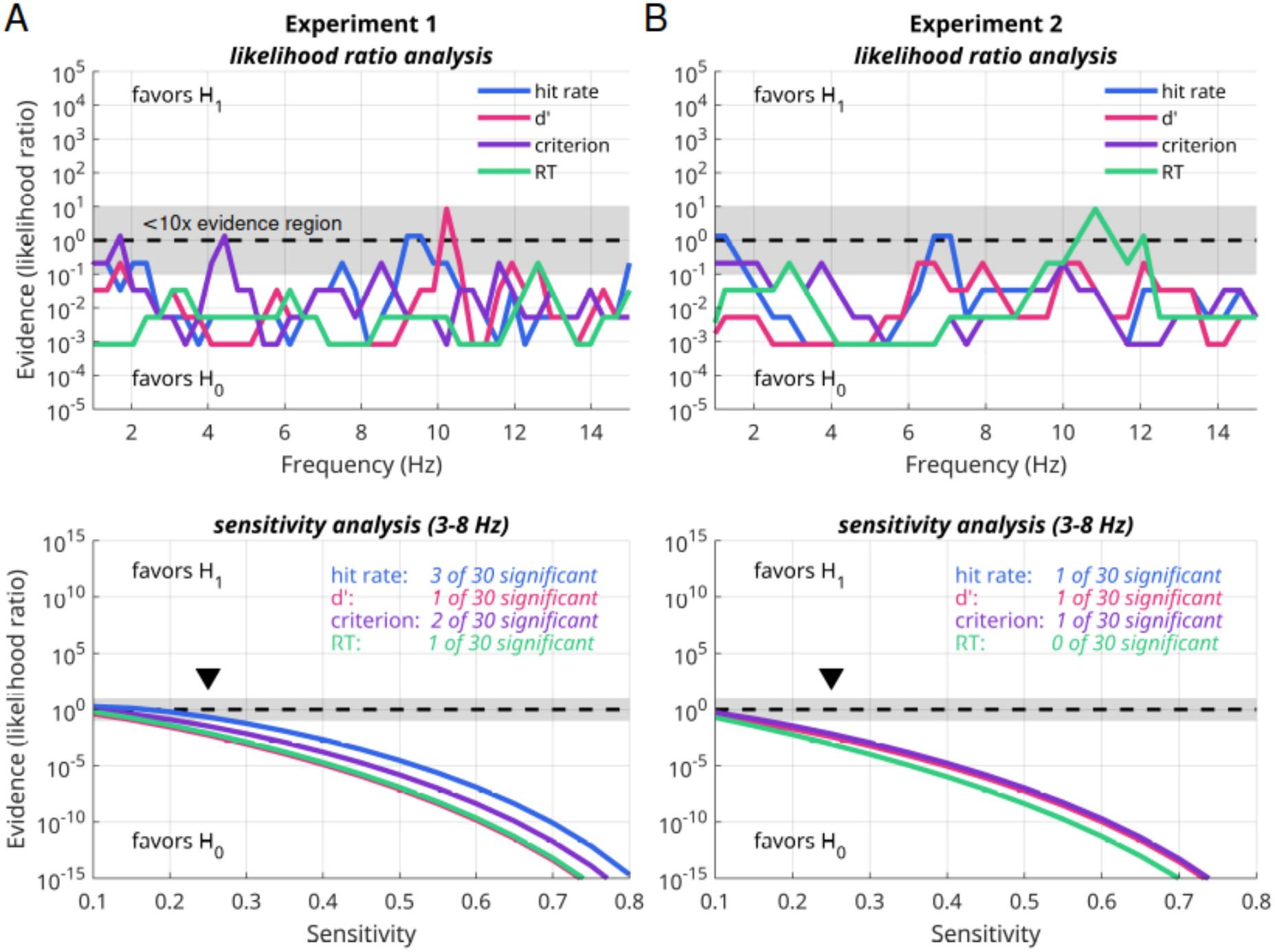
Likelihood ratio and sensitivity analysis supporting the null hypothesis. A) Top panel shows the ratio of evidence for the alternative (H_1_) versus the null (H_0_) hypothesis of no rhythmicity at each frequency, assuming a low test sensitivity of 0.25 (i.e., type-II error rate of 0.75) for Experiment 1. Assuming a threshold of evidence of 10x or greater for either H_1_ or H_0_ (gray shaded area), there was compelling evidence for no rhythmicity for most frequencies and behavioral measures and a few inconclusive effects. The bottom panel shows evidence for theta (3-8 Hz) rhythmicity as a function of the assumed test sensitivity in Experiment 1. Compelling null evidence is obtained for all behavioral measures if test sensitivity is at least greater than 16 to 28%, depending on the measure. B) Same convention as A but for Experiment 2. Top: Compelling evidence for a null effect was observed for most frequencies. Bottom: Evidence for theta rhythmicity strongly favors the null if test sensitivity is greater than at least 12 to 16%, depending on the measure.

To quantify evidence for theta rhythmicity in particular as well as estimate our sensitivity to detect any such effect, we averaged the amplitude across 3-8 Hz before computing likelihood ratios under varying levels of assumed test sensitivity ranging from 0.1 to 0.8. In Experiment 1, when assuming a sensitivity of 0.25, the evidence favored the null hypothesis of no theta rhythmicity for hit rate, d’, criterion, and RT by factors of 4.73, 189.77, 29.96, and 189.77 respectively. Varying the hypothetical sensitivity of our experiment suggests that reliable evidence for the null (<1/10) emerges when sensitivity to detect an effect on hit rates ranges from 0.28 to 0.8, d’ from 0.16 to 0.8, criterion from 0.21 to 0.80 and RT from

0.16 to 0.8. In other words, Experiment 1 was powered to find compelling evidence for an effect that is only detectable in 16 to 28% of participants (depending on the behavioral measure). In Experiment 2, evidence for theta-rhythmic behavior (assuming a sensitivity of 0.25) strongly favors the null for hit rates, d’, and criterion, and RT by factors of 189.77, 189.77, 189.77 and 1201.90 respectively. Reliable evidence for the null (<1/10) emerges for sensitivities spanning 0.16 to 0.8 for hit rate, d’, and criterion, and 0.12 to 0.8 for RT. Thus, even if sensitivity in Experiment 2 is quite low (detecting only 12 to 16% of real effects), the results provide compelling evidence for the null hypothesis.

## Discussion

The question of how spatial attention is distributed across time has long been a topic of interest in cognitive psychology and neuroscience (Cave & Bichot, 1999; Posner et al., 1980; VanRullen et al., 2007). A large number of studies have shown rhythmic fluctuations in attentional performance over time, giving rise to the recent *rhythmic theory of attention* (Fiebelkorn & Kastner, 2018). However, the theory has been met with some controversy due to unsuccessful replications (van der Werf et al., 2022, 2023) and a difficult-to-reconcile diversity of conditions, analysis pipelines, behavioral measures, and frequency ranges over which attentional rhythms do or do not manifest (Brookshire, 2022; Keitel et al., 2022). Here we tested for behavioral rhythms 1) in a standard spatial cueing paradigm 2) with a relatively large number of trials and subjects in two experiments and 3) using signal detection measures to tease apart potential effects of sensitivity or criterion. Across both studies, we observed replicable effects of attention on task performance (sensitivity and RT), but no evidence that these effects rhythmically fluctuated over time.

The most consistent effect across both experiments was a low-frequency (2-3 Hz) fluctuation in detection criterion. Although this effect did not withstand correction for multiple comparisons in either study, it did surpass the uncorrected significance threshold in both experiments. One previous study reported criterion fluctuations around 8 Hz in auditory attention (Ho et al., 2017), but our data may be the first evidence of visual detection criterion fluctuating in a delta range which may be responsible for some of the low-frequency hit-rate fluctuations reported in previous studies. This result should be treated with some skepticism however, since it was not robust enough to survive multiple comparisons correction and because criterion itself was not overall significantly modulated by attention (see Figure 1), leaving the relevance of any such effect to rhythmic theories of attention unclear. A second possible effect on RT was found in the alpha range in Experiment 2, however this should also be interpreted cautiously as it did not survive multiple comparisons correction and was not evident in Experiment 1 (but see Supplementary Figure S1 at 8 DVA eccentricity, which matches the eccentricity of Experiment 2).

Given that our experiments should be relatively well-powered and found clear evidence of standard attentional effects on behavior, we take the present null findings to indicate that putative rhythms in spatial attention may not be as obvious or widespread a phenomenon as previously believed. The likelihood ratio and sensitivity analyses presented in Figure 4 generally confirm the strong evidence for the null hypothesis of no rhythmicity, though some frequencies and measures only provided inconclusive evidence. When considering theta activity in particular, however, we found that the data were anywhere from 4.73 to 1201.90 times more likely under the null than the alternative, depending on the behavioral measure and the experiment. This held across a range of presumed sensitivity of our experiments down to as low as 0.12 for some measures.

However, null results, whether supported by statistical evidence or not, should be interpreted cautiously as there may be several explanatory factors. First, the logic of observing rhythmic fluctuations in behavioral time series (which are the result of averaging over many trials) rests on the idea that a common event across trials (i.e., the cue) can reset the phase of attentional rhythms (Re et al., 2025) such that there is sufficient phase-locking of the attentional rhythm across trials that the relevant behavior can be meaningfully averaged (but see Tosato et al., 2022). Therefore, one possibility for observing null effects could be that the presumed phase-resetting is only weakly or partially effective and trial-averaging fails to capture the oscillation. Our cue was implemented as large luminance change (~120 cd/m^2^), as in other studies on attention rhythms (Fiebelkorn et al., 2013, 2018; Landau & Fries, 2012; Michel et al., 2022) and was sufficient to induce changes in perceptual sensitivity and RT. However, we cannot rule out the possibility that the cue was ineffective at phase-resetting ongoing attentional oscillations without concurrent (i.e., neural) measurement of said oscillations.

A second possibility for the lack of attentional rhythmicity in our data is that our task quantified a purely spatial manipulation of attention and although attentional rhythms have been argued to underlie spatial selection (Fiebelkorn & Kastner, 2018; Helfrich et al., 2018; Landau & Fries, 2012), several studies have highlighted rhythmicity in object-based attentional selection (Fiebelkorn et al., 2013, 2018; Holcombe & Chen, 2013). This raises the intriguing possibility that even in purely spatial tasks, cues which select an object as the focus of spatial attention may inherit their rhythmicity from object-based selection mechanisms rather than spatial ones. Looking back, the study by (Landau & Fries, 2012) used spatial cues seemingly unrelated to object-based selection (as in our experiments), but the cues could have led to object-based selection since there were objects (gratings) on the screen during the entire CTI within which the targets were presented. If object- but not spatial-based selection is rhythmic, then perhaps our placeholder stimuli which also served as cues were treated as separate objects to the targets that appeared within them and thus the target stimuli received no object-based selection.

Third, it should be noted that we did not attempt to directly replicate the previous paradigms (mentioned above) that have shown behavioral rhythms in attention. Therefore, it remains an open possibility that task differences are the cause of the present null effects. This could either be because attentional rhythms are more task specific than previously thought, something about the present study was ill-suited for detecting effects, or prior findings are false positives (perhaps owing to liberal statistical techniques). Perhaps the use of a detection-in-noise task with stimulus absent trials played a role, as this is atypical in the literature on behavioral rhythms.

Of final note, our experiments only demonstrate evidence against *behavioral* rhythms. There is additional evidence in support of the rhythmic theory of attention that comes from observations of neural rhythmicity during attentional performance (Fiebelkorn et al., 2018; Helfrich et al., 2018; Jia et al., 2017; Kienitz et al., 2018; Landau et al., 2015), though there is also some neural evidence against attentional rhythmicity (Melcón et al., 2025). Connecting neural rhythmicity to replicable and theoretically-relevant behaviors, however, should remain an important goal for the field.

## Methods

### Participants

30 participants from the UC Santa Cruz community completed Experiment 1 (Mean age: 21.8, range: 18-30; 20 Female, 9 Male, 1 Non-binary). All participants self-reported normal or corrected-to-normal vision and hearing and English fluency and were compensated for their participation with course credit and/or $40 Amazon gift cards. An additional sample of 30 participants completed Experiment 2 (Mean age: 21.2, range: 18-33; 21 Female, 6 Male, 3 Non-binary). All participants provided informed consent. The procedures performed in this study were reviewed and approved by the University of California, Santa Cruz Institutional Review Board.

### Stimuli

Target stimuli were brief (33 ms) sinusoidal luminance modulated patches with a vertical orientation, 2 cycles per degree spatial frequency, a phase of 0, and near-threshold contrast controlled via staircasing (see below). Targets were pixel-wise summed with uniform white noise of 70% Michelson contrast (generated anew on each trial) and shown within a circular aperture subtending 2 DVA. On target absent trials (50% of trials, randomly determined) only noise was presented. Black placeholders denoted the two possible stimulus locations on each trial (see Figure 1) and were created by drawing the four corners of a square subtending 2.2 DVA with each line segment subtending 0.7 DVA. A central crosshair-plus-bullseye (Thaler et al., 2013) was drawn as a fixation point throughout each trial and subtended 0.6 DVA. Spatial cues consisted of a 100 ms change of the placeholder at the cued location from black (~0 cd/m^2^) to white (~120 cd/m^2^).

Stimuli were presented on a 24 inch (1920 by 1080 pixel) gamma-corrected LCD gaming monitor running at 60 Hz (Ben Q Zowie) viewed from a distance of 57 cm via chin rest. Stimulus presentation and response collection was controlled using custom PsychToolbox-3 (Kleiner et al., 2007) and MATLAB (2019a) scripts running under Linux (Ubuntu 18.04).

### Task Design

Cues were 80% valid and signaled the left or right side as likely target locations randomly and with equal probability. The cues were independent of the target presence and simply signaled where the stimulus was likely to occur, not whether it was likely to contain a target. Feedback was presented across all experiments in the form of a brief “beep” following incorrect responses.

In Experiment 1, the contrast of the target was controlled continuously throughout the experiment using two interleaved 1-up, 3-down staircases with a 0.8% contrast step size in order to target an overall detection rate near ~80% (García-Pérez, 1998). The starting point of the two interleaved staircases was based on the preceding practice block (100 trials), the data from which were fit with a cumulative Gaussian psychometric function and the 80% detection threshold was estimated and adjusted by +1% and −1% contrast to create staircase starting values above and below the estimated threshold. The resulting mean Michelson contrast of the target was 6.8% (SD = 0.93). In Experiment 1, stimulus eccentricity also varied across blocks between 4, 8, and 12 DVA with the order counter-balenced across participants. This range of eccentricities is within the range of previous studies on behavioral rhythms (5 DVA in Landau & Fries, 2012 and around 9.4 DVA in Fiebelkorn et al., 2018). In Experiment 1, the time between cue offset and target onset (the cue-target interval, or CTI) was sampled randomly from a uniform distribution between 300 and 1300 ms in 33 ms steps. See Supplementary Figure S6 for a plot of contrast changes and performance changes over each experimental block in Experiment 1 and 2.

In Experiment 2, the contrast of the target was determined by a 1-up, 3-down staircase procedure (190 trials) run at the beginning of each session. The contrast threshold was estimated from the mean of all but the first two staircase reversals and was then fixed throughout the rest of the session (mean target contrast = 7.4%, SD = 1.6). Stimulus eccentricity was fixed at 8 DVA and the CTI was randomly sampled from a uniform distribution between 200 and 1000 ms in 33 ms steps.

### Procedure

See Figure 1A for a task schematic with event timing. Participants were tasked with detecting targets as quickly and accurately as possible by pressing the left arrow key with the index finger of their right hand if they perceived the target or by pressing the down arrow key with the middle finger of their right hand if they saw only noise. Participants were informed of the cue validity and target probability and were instructed to use the cues to shift attention to the cued location without moving their eyes. Participants started each session with 100 or 200 practice trials as needed until they felt comfortable with the task. In Experiment 1, participants completed 1,800 trials of the main task split over two sessions of testing (separated by a minimum of 1 day but not more than 7), except for three subjects who only completed one 900-trial session. In Experiment 2, participants completed 1,600 trials of the main task split across 2 sessions (most separated by 1-6 days but 3 participants had 2-5 week separations), except for two subjects who only completed one 800-trial session. Subjects with a single session of data were used in all analyses shown here, however, removing them did not change the overall pattern of statistical effects. Self-paced breaks were taken in between blocks of 100 trials.

### Data Analysis

Before any data analysis, trials were removed if the RT was faster than 100 ms or slower than 3 seconds as a way of excluding premature responses and lapses (1.1% of trials rejected in Experiment 1 and 0.4% in Experiment 2). To first assess whether our task successfully manipulated attention as expected, we analyzed sensitivity (d’), criterion, and RT for all valid and invalid trials (and for each eccentricity in Experiment 1), collapsing over all CTIs. According to Signal Detection Theory, *d’* is computed using the hit rates (HR) and the false alarm rates (FAR) as the *norminv*(HR) − *norminv*(FAR) and criterion (*c*) is −0.5*(*norminv*(HR) + norminv(FAR)). We used the log-linear correction for zero cell counts (Stanislaw & Todorov, 1999). For all RT analysis, the geometric mean across trials was used.

To analyze rhythmicity of the behavioral time series, we computed the HR, d’, c, and RT at each CTI separately for valid and invalid trials and then subtracted valid from invalid trials to isolate attention-related effects over time and to boost any potential oscillation in the data which is theoretically counter-phased between attended and unattended locations. The time series for each behavioral measure and each subject were then decomposed into amplitude spectra via FFT using the following procedure, closely following that of (Fiebelkorn et al., 2013). First, the time series were detrended using a second-order polynomial to remove very slow fluctuations (less than ~1 Hz). Second, the detrended time series was tapered with a hamming window. And third, the FFT was taken using zero-padding to achieve a frequency resolution of 0.34 Hz. Finally, the absolute value of the positive frequencies in the FFT output were stored as the amplitude spectrum for a given participant and condition.

For statistical analysis of the overall effectiveness of the attentional cues in Experiment 1 (i.e., Figure 1B), we conducted 2-by-3 repeated-measures ANOVAs predicting either d’, criterion, or RT from validity (valid or invalid) and eccentricity (4, 8, or 12 DVA) and their interaction. For the analogous analysis in Experiment 2 (Figure 1C), we used paired-samples t-tests to compare d’, criterion, and RT on valid and invalid trials as there was no eccentricity manipulation in Experiment 2.

For statistical analysis of the FFT of the time series, we used a shuffling-in-time approach to construct permuted distributions of spectral amplitudes under the (non-parametric) null hypothesis that the time series has no temporal structure. Although the shuffling-in-time approach for null hypothesis testing has been recently criticized for being too liberal as it tests the hypothesis that there is no temporal structure at all in the real data rather than specifically testing for rhythmic temporal structure (Brookshire, 2022), we nevertheless started with this approach to keep our analysis comparable to previous studies (Fiebelkorn et al., 2013; Landau & Fries, 2012) and reasoned that a liberal method should maximize sensitivity to find any effect which could subsequently be scrutinized with more stringent analysis to assess robustness. To this end, on each of 1000 permutations, we shuffled the original mapping between CTI and behavioral response at the trial level for all trials belonging to a given subject and condition (i.e., validity, or eccentricity) and constructed a surrogate time series based on the shuffled trial-level data. Then, the exact same FFT analysis pipeline was performed on the shuffled values, generating 1000 surrogate amplitude spectra for each participant. The real amplitude spectra were then averaged over participants as were each of the 1000 permuted spectra, giving rise to a real mean amplitude value for each frequency between 1 and 15 Hz (the Nyquist frequency) and 1000 permuted mean values. We then plotted the real mean spectra along with the 95th percentile of the distribution of permuted mean spectra to assess whether any frequency contained higher amplitude than expected under the null hypothesis of no temporal structure. To correct for multiple comparisons across frequencies, we used a Max-Based correction procedure (Nichols & Holmes, 2002) whereby on each permutation the largest amplitude across all frequencies was stored to form a distribution of the largest amplitudes expected under the null. The 95th percentile of this distribution formed a corrected threshold by which to compare the real mean values for significance testing. The Max-Based method was recently found to jointly maximize statistical sensitivity and specificity as compared to the False Discovery Rate or Bonferroni correction in simulated time series data (Tosato et al., 2022).

### Likelihood Ratio and Sensitivity Analysis

To quantify the relative evidence our results provide for the null hypothesis of non-rhythmicity versus the alternative hypothesis, we adopted the likelihood ratio approach advocated for by (Schwarzkopf & Huang, 2024). Following practice in the field (Fiebelkorn et al., 2013; Landau & Fries, 2012), our hypothesis testing framework relies on non-parametric permutation testing, which is important in this context because amplitude data are non-normally distributed and because the appropriate null hypothesis is not an effect of zero since there is virtually never zero amplitude in any signal (even a random signal has some energy at all frequencies). Because of this, it is not obvious how the typical (parametric) Bayes factor approach could be used to quantify the strength evidence for the null. The method described in (Schwarzkopf & Huang, 2024) however, is suitable for this situation as it relies only on making a binary decision (i.e., significant or not) for each subject, which permutation testing can readily provide.

To this end, we first assess, for each frequency and each subject, whether the amplitude in the actual data surpasses the 95th percentile of the (subject-specific) permuted data (n=1,000 permutation). Then, the number of significant effects for a given frequency is summed across subjects. The probability of observing *k* significant effects out of *n* = 30 subjects can be computed from a binomial probability distribution under the null hypothesis that any significant effect arises by chance with a false positive rate of α = 0.05 (binopdf(n, k, α), in MATLAB). The probability of alternative hypothesis can be represented as the probability of observing *k* significant effects out of *n* = 30 subjects under the alternative hypothesis that the effect is present in all subjects but the sensitivity of the measurement procedure (i.e., the attention manipulation, analysis pipeline, stimulus, number of trials, etc) limits the probability of detecting true effects (i.e., the test *sensitivity*). We first assumed a relatively conservative (i.e., low) sensitivity of our procedure at 0.25 (binopdf(n, k, 1-β), where β is the type-II error rate of 0.75 in this case), capturing the idea that if the effect were present in every subject, our methods are likely sensitive enough to detect it in 25% of cases. We view this as a conservative underestimate given the high number of trials we recorded per subject, the individualized staircase approach we used to ensure performance was in a sensitive range, the prevalent effects of attention on sensitivity and RT observed in both experiments (see Figure 1), and the fact that the shuffling-in-time permutation testing procedure, if anything, has high sensitivity at the cost of inflated false positives (Brookshire, 2022). However, we later test how varying this assumption impacts inference. With all this this mind, we can derive a (bidirectional) evidence ratio (akin to a likelihood ratio or Bayes factor) as the ratio of the probability (*P*) of the data (*D*) under the alternative versus the null hypothesis:

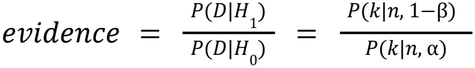

Where evidence values >1 indicate greater likelihood of the alternative and evidence <1 (approaching zero) indicate greater evidence for the null. Practically, an evidence value of 10 or 1/10 (10^-1^) indicate that the data are 10 times more likely under the alternative or null hypothesis, respectively, which can be considered a reasonable evidence criteria as it would move someone who assigned 50/50 odds to either hypothesis before the experiment to an updated belief of 90% probability of either the null or alternative being true. This evidence ratio was computed for each frequency and each behavioral measure (Figure 4).

To assess the strength of evidence for theta (3-8 Hz) rhythmicity in particular while testing the sensitivity of any conclusions to assumptions about the likelihood of detecting real effects (i.e., test sensitivity), we computed evidence ratios for amplitude averaged over 3-8 Hz under varying levels of test sensitivity between 0.1 and 0.8. This analysis therefore estimates the likelihood of the null and alternative hypothesis for theta rhythmicity under different assumptions about the likelihood of observing a positive effect at the subject level. Note that assuming higher sensitivity than 0.25 or a higher false positive rate than 0.05, which is probably closer to the truth, would lead to increasing evidence for the null. Thus our approach likely underestimates the true strength of evidence our data provide in favor of the null hypothesis.

## Data Availability Statement

All raw data and analysis code used in the present paper will be made available upon publication through the Samaha Lab’s Open Science Framework (OSF) repository at (https://osf.io/ahm6c/).

## Ackknowledgements

I would like to thank Sydney Abrahamson, Malachi Oliver, and Mackenzie Elias for assistance with data collection.

## Funding

U.S. National Science Foundation award # 2615045

## Supplemental Figures

**Figure S1.**
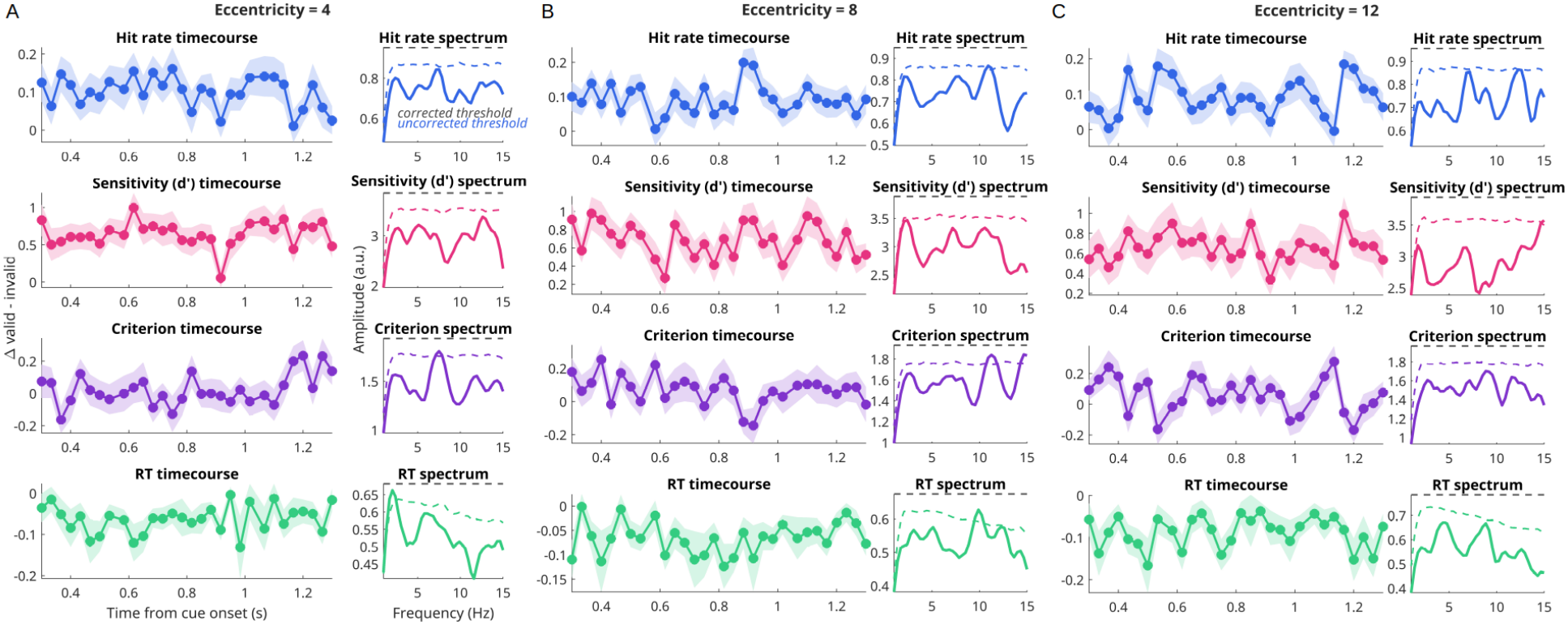
Time course and spectra of attentional effects on behavior from Experiment 1, broken down by eccentricity. Same conventions as Figure 2 (main text).

**Figure S2.**
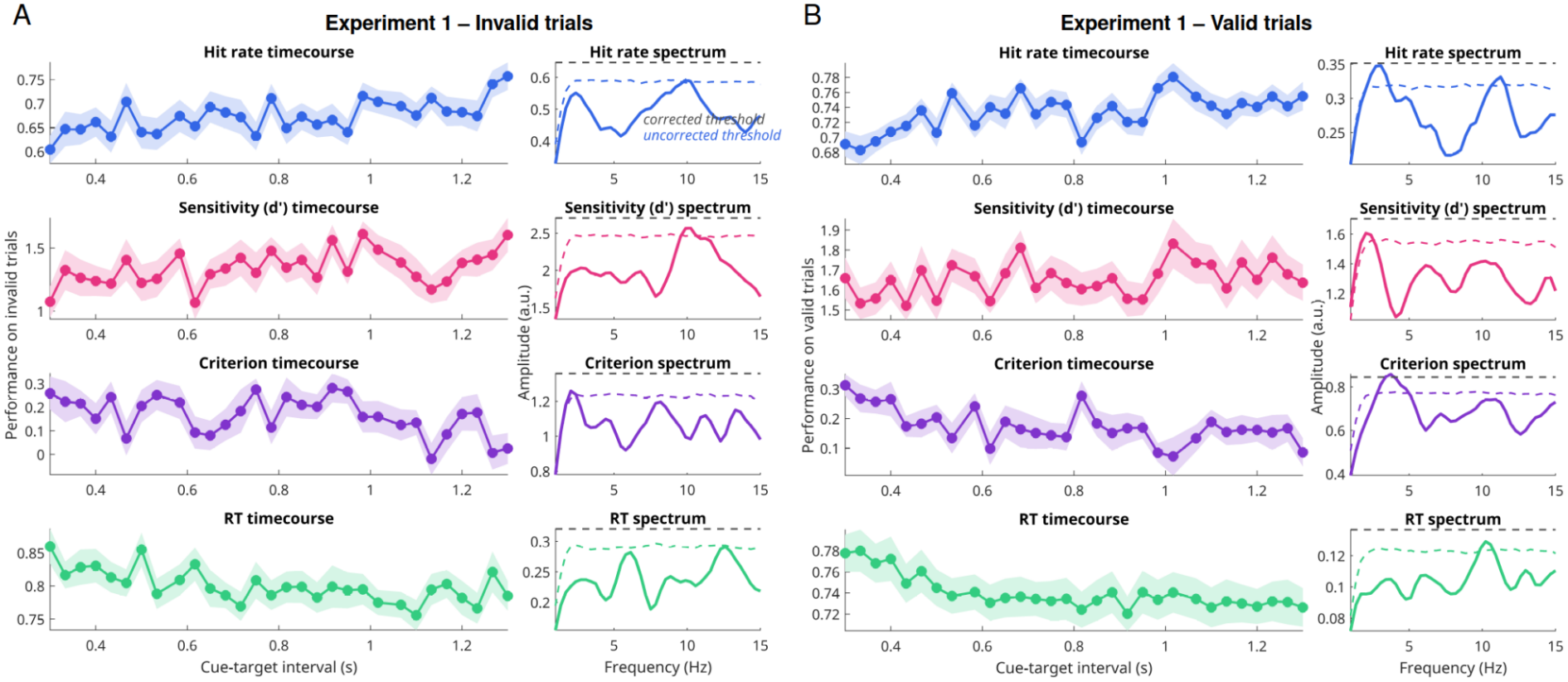
Time course and spectra of attentional effects on behavior from Experiment 1 separated for invalid (left column) and valid (right column) trials. Same conventions as Figure 2 (main text).

**Figure S3.**
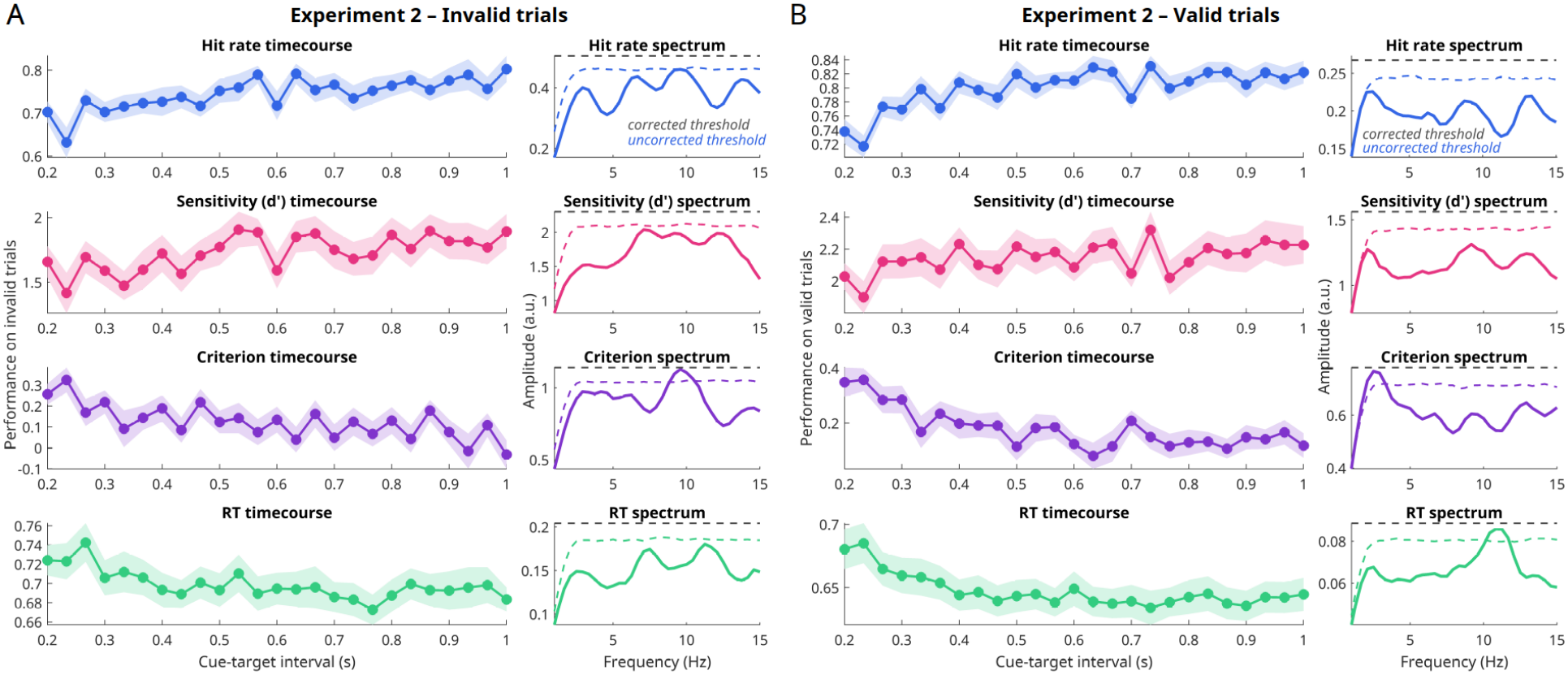
Time course and spectra of attentional effects on behavior from Experiment 2 separated for invalid (left column) and valid (right column) trials. Same conventions as Figure 2 (main text).

**Figure S4.**
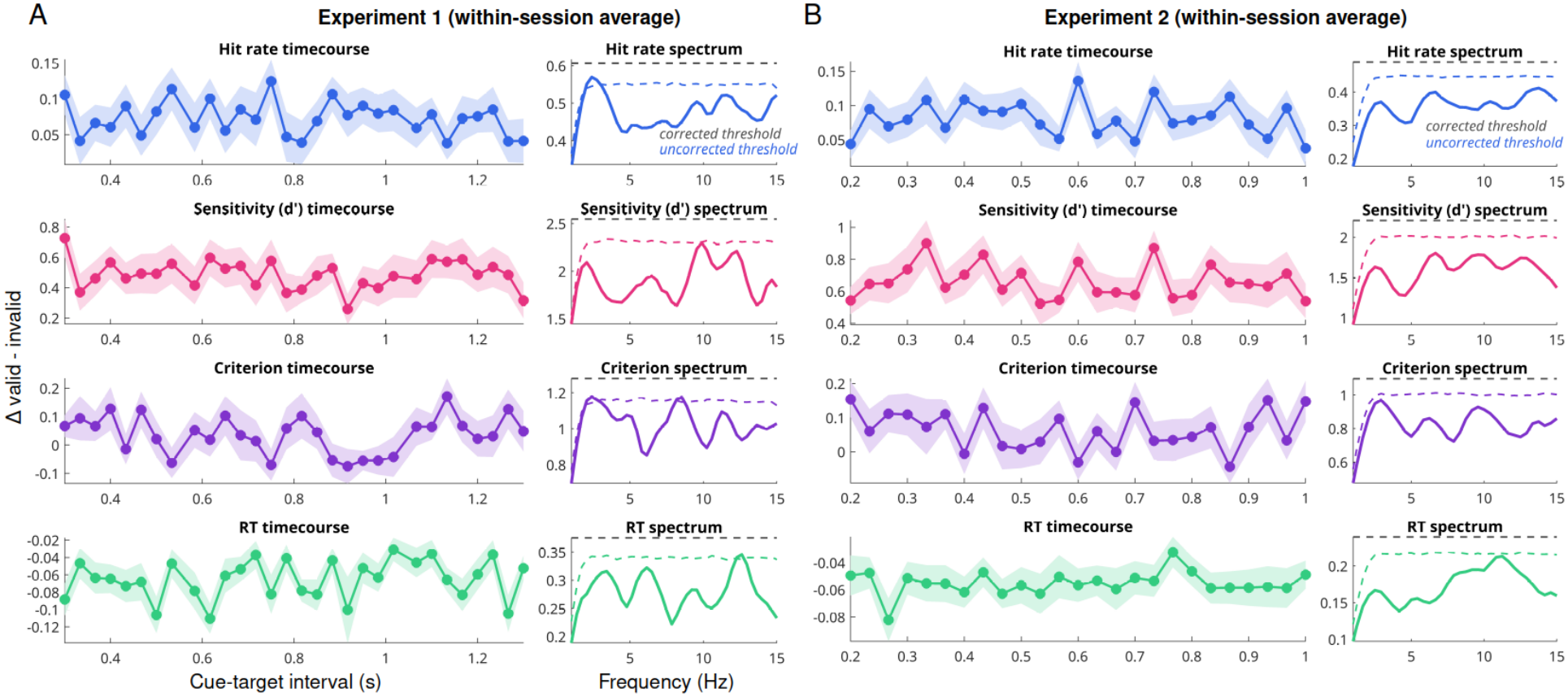
To test whether averaging behavioral time courses across sessions within an individual was responsible for the observed null results (due, potentially, to an inconsistent phase relationship across sessions), we re-ran the main analysis after performing the FFT on each session first, prior to averaging the spectra across sessions for each participant. This also revealed no significant (corrected) behavioral rhythms, suggesting a lack of phase consistency across testing days is unlikely the reason for null effects. Left, panel A shows results for Experiment 1 and right panel B shows results for Experiment 2.

**Figure S5.**
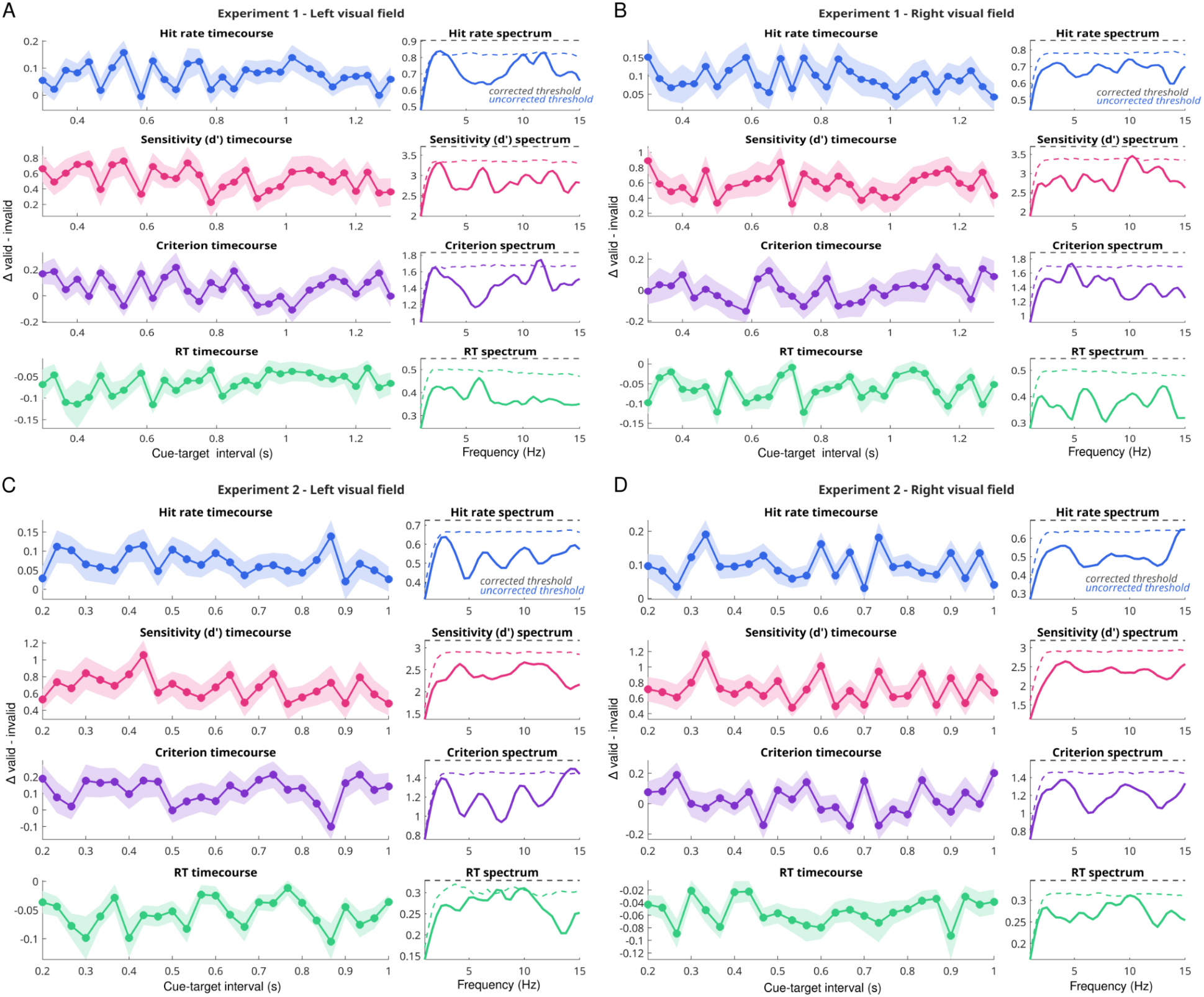
Results broken down separately for left visual field (panels A and C) and right visual field (Panels B and D) stimuli for both Experiment 1 (left column) and Experiment 2 (right column).

**Figure S6.**
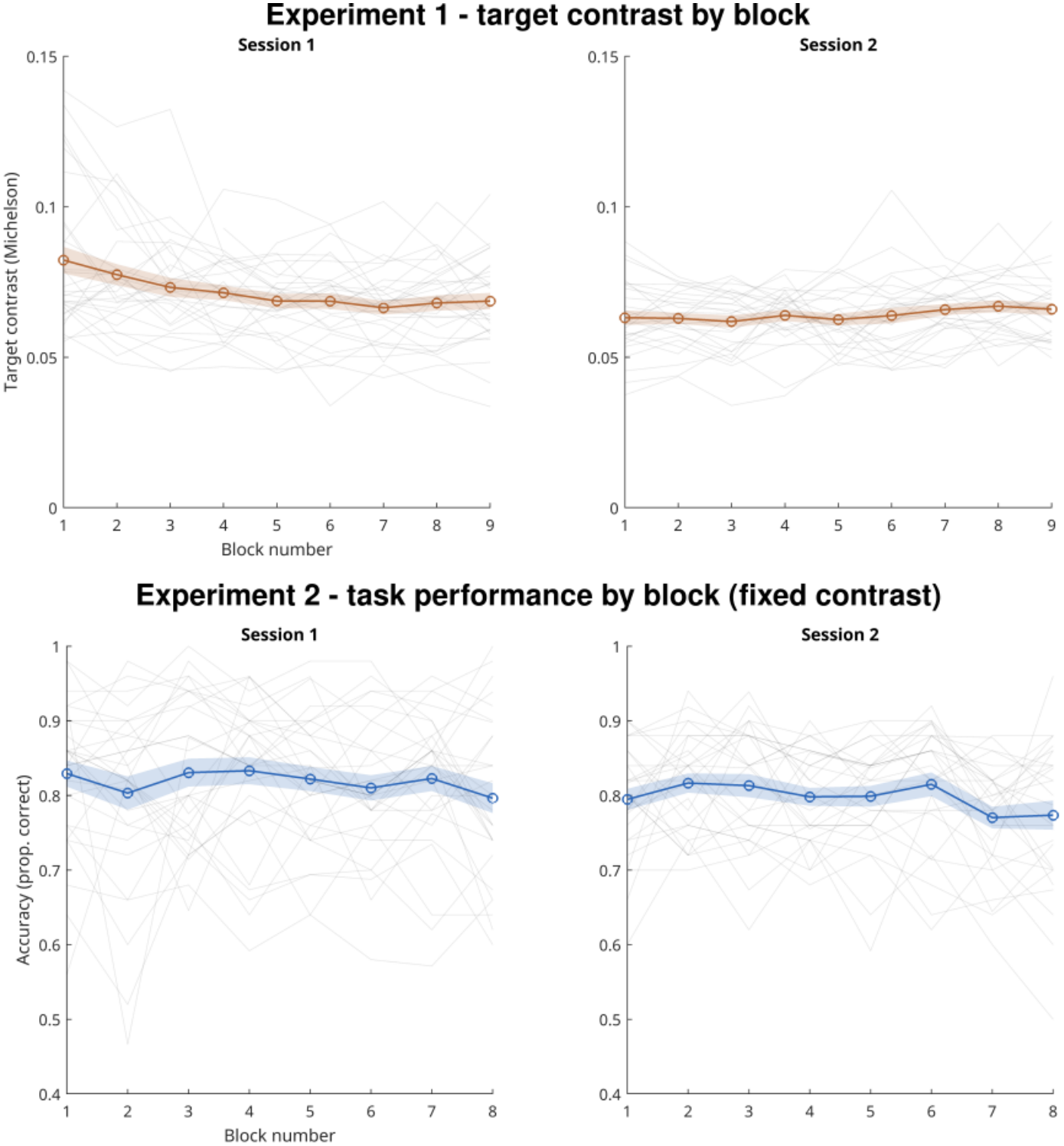
Target stimulus contrast (top row) in Experiment 1 across task blocks and sessions. Performance (proportion correct; bottom row) in Experiment 2 across task blocks and sessions. Thin grey lines show individual subjects and shaded bands denote means and ±1 SEM across subjects.

## Notes

### Competing Interest Statement

The authors have declared no competing interest.

